# Density-dependent activation of the sedentary chromosomal integron drives phage defense in *Vibrio cholerae*

**DOI:** 10.64898/2026.12.12.773516

**Authors:** Emily M. Kibby, Kimberley D. Seed

## Abstract

Bacteria have evolved hundreds of defenses to protect themselves from viruses (phages), yet the factors regulating defense system expression in native contexts remain largely unknown. In the human pathogen *Vibrio cholerae*, many defenses reside in the sedentary chromosomal integron (SCI), which is traditionally viewed as a transcriptionally silent gene reservoir whose cassettes are expressed only when positioned near the active cassette promoter, despite cassette order being highly stable across pandemic isolates. Here, we show that *V. cholerae* employs quorum sensing to activate SCI expression at high cell density, conferring enhanced phage defense without cassette shuffling. Transcriptomic profiling and transcription start site mapping reveal widespread density-dependent upregulation driven by numerous internal SCI promoters. This density-dependent activation extends to contemporary clinical isolates, and leveraging low-cell-density host strains improves phage detection from patient stool samples. Together, our findings reveal how *V. cholerae* dynamically harnesses its native SCI defense repertoire to counter phages.

## Introduction

To protect themselves from viruses (phages), bacteria have evolved hundreds of diverse defense systems^1^. Although expression levels are increasingly recognized as critical for defense function^2^, the factors that control defense system expression in their native hosts remain poorly characterized^2,3^. Yet, dynamic, context-dependent expression can alter phage susceptibility across growth states and environments in ways that standard *in vitro* sensitivity assays can fail to capture. Defining the environmental signals that control phage resistance is particularly pressing for *Vibrio cholerae*, the causative agent of the diarrheal disease cholera, where higher burdens of lytic phages in patient stool have been correlated with less severe disease^4^ and phage-based prophylaxis and therapies have been proposed^5,6^.

Because *V. cholerae* reaches high cell density (HCD) during infection^7,8^, and such populations create prime conditions for phage transmission^9^, density-dependent regulation may be especially important for defense control in this pathogen. Targeted analyses have shown that quorum sensing (QS), a cell-cell communication mechanism that coordinates density-dependent behaviors^10^, upregulates specific defense systems at HCD in *P. aeruginosa*^11^, *Serratia spp*.^12^, and *V. cholerae*^13,14^. In *V. cholerae*, LuxO regulates expression of two master regulators, HapR at HCD and AphA at low cell density (LCD), which in turn control activities such as biofilm formation, virulence, and natural competence^15,16^. However, the extent to which QS serves as a global strategy to regulate defense system expression and protect vulnerable high-density populations of *V. cholerae* from phage attack has remained unclear.

In 7^th^ pandemic El Tor (7PET) *V. cholerae*, the lineage driving the ongoing cholera pandemic, many defense systems reside on mobile or chromosomal genetic islands^17,18^ (Fig. 1a), the largest of which is the sedentary chromosomal integron (SCI)^18^. This island harbors an array of *attC*-site-flanked gene cassettes that can be shuffled by the associated integrase (*intIA*), but which are canonically thought to remain transcriptionally silent unless positioned near the cassette promoter (Pc) at the beginning of the array^19^ (Fig. 1b). Despite generally lacking functional annotations, this ∼120 kb region was recently revealed as a rich reservoir encoding over a dozen novel phage defense systems^20^. Crucially, however, SCI defenses in *V. cholerae* conferred protection only when artificially overexpressed or when relocated next to the Pc^20,21^. Because clinical 7PET genomes show little evidence of internal cassette shuffling^20,21^, and recent work has suggested that SCI diversification is driven mainly by external cassette acquisition rather than internal shuffling^21^, it has remained unclear whether and how *V. cholerae* harnesses these defenses from their native positions in the SCI array.

**Fig. 1:**
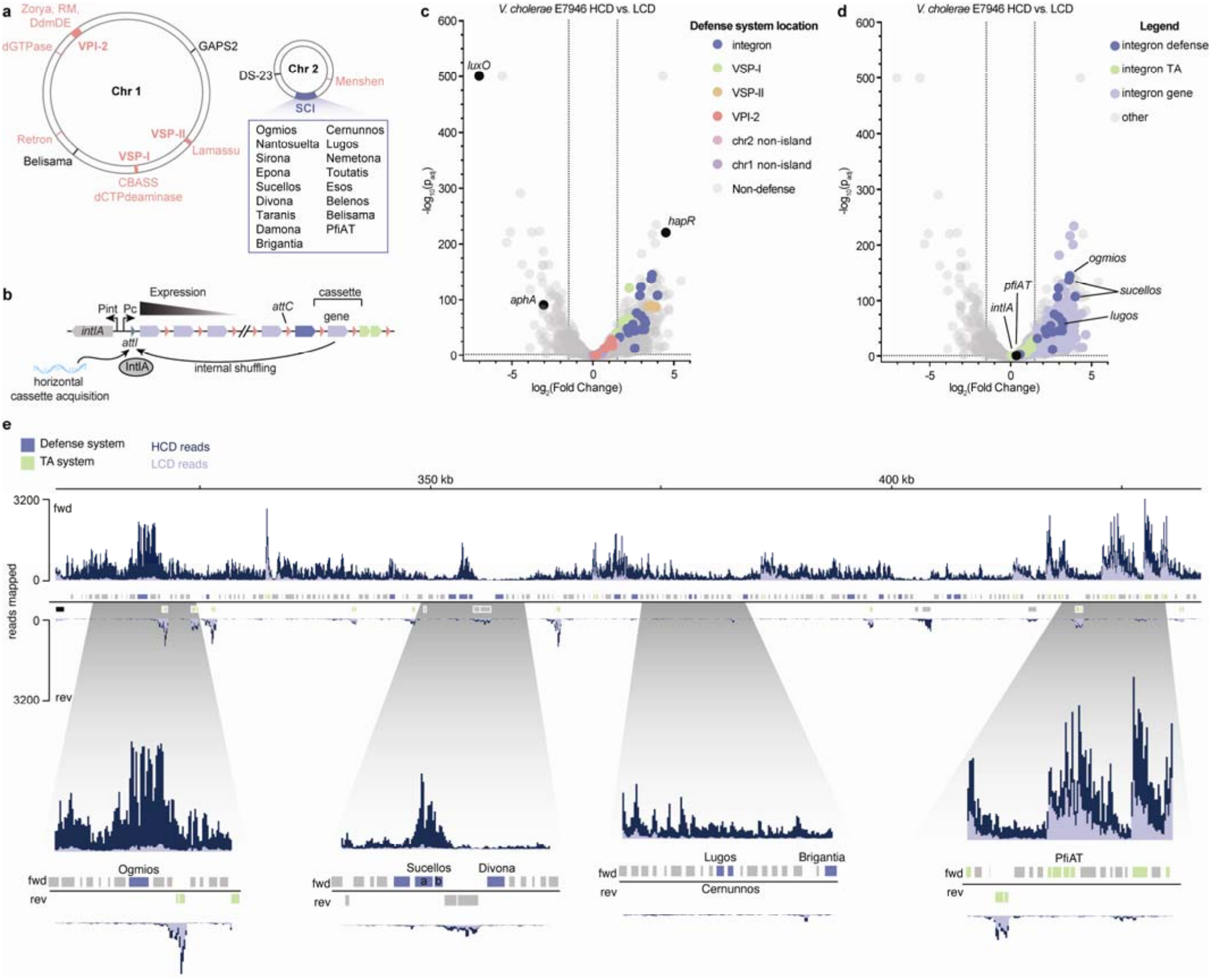
HCD-locked *V. cholerae* shows global upregulation of the SCI. **a**. Diagram of the *V. cholerae* E7946 defense network across both chromosomes (chr). Defense systems were predicted using DefenseFinder^23–26^, and genetic islands harboring defense systems are indicated with bold text. Features in pink are deleted in the SCI^+^ (Δother-def) strain background. Defenses located in the sedentary chromosomal integron (SCI) are listed in the box below chromosome 2. VSP (*Vibrio* seventh pandemic island). VPI (*Vibrio* pathogenicity island). **b**. Canonical model of the regulation and diversification of the *V. cholerae* SCI^19,21^. The independently regulated integrase (*intIA*) binds to attachment (*attC*) sites flanking cassettes to reshuffle existing cassettes or integrate horizontally acquired cassettes at the integration site (*attI*), thereby promoting genetic diversity. Cassette expression is thought to be controlled by the cassette promoter (Pc), while cassettes far from the Pc are thought to be transcriptionally silent. **c–d**. Differential expression analysis comparing defense system expression in HCD- vs. LCD-locked mutants of *V. cholerae* E7946. (c) Genes related to quorum sensing are labeled and indicated with black dots (*hapR, aphA, luxO*) and defense systems are color-coded by their location in the genome. (d) The same data as shown in (c), with a different color scheme to highlight integron-encoded genes. SCI-encoded toxin-antitoxin (TA) systems are in green, SCI-encoded defenses detected by DefenseFinder^23–26^, including the TA system PfiAT, are in dark purple, and all other genes in the SCI are in lavender. The associated integrase (*intIA*) is annotated in black. Data represent DESeq2^27^ analysis using *n* = 3 biological replicates. **e**. Bedgraph of RNA-seq reads mapped to the *V. cholerae* E7946 SCI. Reads mapped from the HCD-locked mutant are in dark purple, while the reads mapped for the LCD-locked mutant are in lavender. Forward reads are on the top, while reverse reads mapped are on the bottom. Below are expanded views of the indicated regions, with defense systems labeled in dark purple and TA systems labeled in green. Data represent the average number of reads mapped in *n* = 3 biological replicates.

Here, we globally assessed the role of QS in regulating the *V. cholerae* defense network and discovered that QS promotes expression of nearly all SCI-encoded defense systems. Notably, this HCD-driven upregulation drives functional phage defense directly from native SCI loci without cassette shuffling, protecting *V. cholerae* from diverse viral threats. This expression pattern is conserved in diverse isolates of 7PET *V. cholerae* under different environmental conditions. These findings reveal that QS unlocks a large *in situ* defense reservoir in the SCI, enabling 7PET *V. cholerae* to withstand phage attack when dense bacterial populations are most threatened by predation-mediated collapse.

## Results

### High cell density-locked V. cholerae shows massive upregulation of the sedentary chromosomal integron

To test whether QS broadly upregulates phage defense in *V. cholerae*, we generated mutations in the master QS regulator LuxO in the early 7PET strain E7946 to lock cells in a high (Δ*luxO*) or low (LuxO^L104Q^)^22^ cell density signaling state and profiled their transcriptomes by RNA-seq. Across the genome, 19 of the 29 defense systems identified in this strain were upregulated at HCD relative to LCD, encompassing all annotated components of each system, except the fourth gene of the CBASS operon (Supplementary Table 1). Consistent with prior targeted investigations in 7PET strains E7946^13^ and C6706^14^, we observed density-dependent upregulation of CBASS, dCTPdeaminase, and Lamassu/DdmABC. Strikingly, we also found that 16 of the 17 defenses encoded in the SCI were upregulated at HCD (Fig. 1c & d, Supplementary Table 1), pointing to broad activation of SCI-encoded defenses from their native loci—a pattern strongly deviating from the canonical expectation that cassettes distal from the Pc remain transcriptionally silent^19^.

Inspecting the broader SCI transcriptome revealed that HCD upregulation extended well beyond the known phage defense systems (which comprise just 9% of SCI coding sequences): 150 of 202 (74%) SCI coding sequences were significantly upregulated in the HCD-locked mutant (Fig. 1d, Supplementary Table 1). The *V. cholerae* SCI encodes more than 15 toxin-antitoxin (TA) systems that are thought to stabilize the arrangement of this genomic island and help ensure maintenance in daughter cells^28^. Notably, none of the 36 genes belonging to reported TA systems in the SCI were upregulated at HCD (Fig. 1d, e, Supplementary Table 1). This includes the PfiAT toxin-antitoxin system, which is also annotated as a defense system by DefenseFinder^23–26^, but which has been linked to minimizing prophage production rather than lytic phage defense^29^. Consistent with being controlled by their own promoters^30^, SCI-encoded TA systems are not regulated by QS, and neighboring genes downstream of TA loci typically show a similar lack of QS responsiveness, likely reflecting shared regulation from TA promoters. Taken together, these data indicate that QS drives widespread upregulation across much of the SCI, including the vast majority of its phage defense repertoire.

### Integron-encoded defenses confer density-dependent phage protection independent of integrase activity

To test whether QS-mediated upregulation of the SCI alters phage susceptibility at HCD, we engineered a defense-depleted *V. cholerae* E7946 strain background, hereafter SCI^+^ (Δother-def), in which nearly all non-integron defense-associated islands and standalone systems were deleted (Fig. 1a, pink text). Deleting these background defenses also allowed us to assay an expanded panel of phages (X29, 57, iii, iv, 145) that otherwise fail to plaque on wild-type *V. cholerae* E7946 (Extended Data Fig. 2a). Challenging density-locked mutants of both WT and SCI^+^ (Δother-def) strains across a phage panel revealed modest differences in plaquing efficiency between LCD- and HCD-locked cells for several phages, including X29, 57, iii, iv, and 145, as well as an ICP3 isolate (Fig. 2a, Extended Data Fig. 2a).

**Fig. 2:**
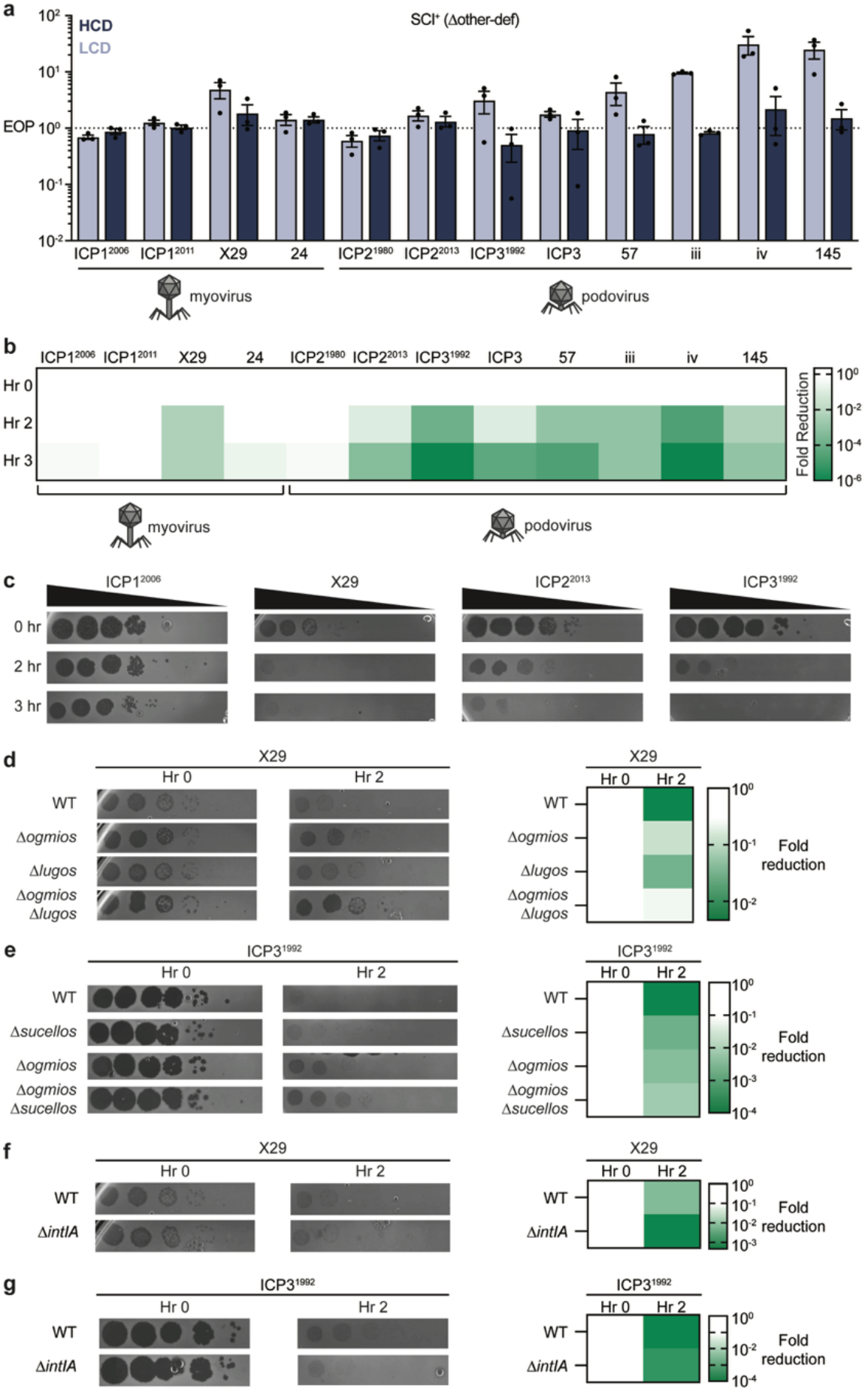
SCI-encoded defenses confer density-dependent phage protection. **a**. Efficiency of plaquing (EOP) of a panel of phages on density-locked mutants of SCI^+^ (Δother-def) *V. cholerae*. EOP was calculated by comparing plaque formation on the SCI^+^ (Δother-def) strain with a wild-type allele of *luxO*. Phages are grouped by morphotype as indicated by the diagram below. See Supplementary Table 7 for a list of all phages used in this study. Data represent the mean ± standard error of the mean (s.e.m.) of *n* = 3 biological replicates, shown as individual points. **b**. Spot-plating assay measuring phage replication on SCI^+^ (Δother-def) bacterial lawns with wild-type (WT) quorum sensing networks grown for 0, 2, or 3 hours before spotting phage. Fold reduction in plaquing efficiency was calculated by comparison to WT at Hr 0. For b and d–g, data represent the geometric mean of *n* = 3 biological replicates. **c**. Representative images of the spot-plating data quantified in (b). **d–g**. Spot-plating of phage X29 (d and f) or ICP3^1992^ (e and g) on SCI^+^ (Δother-def) bacterial lawns with the indicated genotype grown for 0 or 2 hours, analyzed as described in (b).

Because genetically locked mutants hold cells in fixed signaling states, we next sought to assay density-dependent defense phenotypes across growth states in strains with wild-type QS signaling pathways. To do this, we performed a spot-plating assay on bacterial lawns grown for 0, 2, or 3 hours before phage addition^31,32^. We observed that the myovirus X29, and podoviruses ICP2^2013^, ICP3^1992^, ICP3^2013^, 57, iii, iv, and 145 showed markedly reduced plaquing on lawns grown for 2 or 3 hours compared with initial plaque formation at T=0 (Fig. 2b, Extended Data Fig. 2b). Several phages that had subtle phenotypes in standard plaque assays on the HCD-locked mutant were more robustly restricted on SCI^+^ (Δother-def) lawns after 2 hours of growth. By contrast, the myovirus ICP1, which is the vibriophage most commonly isolated from cholera patient stool samples^4,33^, was unaffected across these density comparisons (Fig. 2a–c). Although plasmid overexpression of SCI-encoded defense systems Ogmios and Esos protected against ICP1^20^, the ∼12- and 8-fold HCD expression increases observed here for Ogmios and Esos, respectively, were insufficient to restrict ICP1. This phage-specific susceptibility suggests that the protection we observe reflects the activity of density-regulated SCI-encoded defenses, rather than broadly protective physiological changes at higher cell density.

Previous plasmid-based screens showed that Ogmios or Lugos overexpression restricts phage X29, whereas Ogmios or Sucellos overexpression restricted ICP3^20^. To test whether these defense systems were responsible for the density-dependent restriction we observed, we constructed single and double deletions of *ogmios, lugos*, and *sucellos* in the SCI^+^ (Δother-def) background and evaluated X29 and a distinct ICP3 isolate (ICP3^1992^) susceptibility on lawns grown for 0 or 2 hours (Fig. 2d, e). Deletion of *ogmios* had the largest impact on both ICP3^1992^ and X29 plaquing after 2 hours, whereas deleting *lugos* or *sucellos* alone had little to no effect. However, double deletions (Δ*ogmios* Δ*lugos* and Δ*ogmios* Δ*sucellos*) showed increased plaquing compared with Δ*ogmios* alone after 2 hours, indicating that in their native context, the collective activity of SCI-encoded defenses promotes phage restriction at HCD.

Under our experimental conditions, *V. cholerae* is not naturally competent for acquiring external cassettes. However, internal shuffling mediated by the SCI-associated integrase (*intIA*) could still occur, potentially generating heterogeneous populations with altered cassette positioning that could appear as broad SCI upregulation in bulk RNA sequencing. To test whether integrase activity contributes to density-dependent phage defense, we constructed a Δ*intIA* mutant in the SCI^+^ (Δother-def) background and assayed X29 and ICP3^1992^ on lawns grown for 0 and 2 hours (Fig. 2f, g). The Δ*intIA* mutant retained robust phage defense against both phages after 2 hours, demonstrating that density-dependent defense does not rely on integrase-mediated shuffling. This is also consistent with *intIA* not being transcriptionally upregulated in HCD-locked *V. cholerae* (Fig. 1d) and instead points toward QS-responsive internal promoters driving SCI activation. Notably, these results provide the first evidence that SCI-encoded defenses protect against phages from their native loci in *V. cholerae* and show that density-dependent regulation impacts phage susceptibility.

### Master QS regulators control integron-mediated phage defense

To investigate how QS controls SCI-mediated phage defense, we targeted master QS regulators in *V. cholerae*. QS-dependent behaviors in *V. cholerae* are largely regulated by AphA at LCD, or HapR at HCD, and VqmA has been shown to be a parallel pathway regulating some behaviors including biofilm formation^10,16,34,35^ (Fig. 3a). We individually deleted *hapR, aphA*, and *vqmA*^35^ in the SCI^+^ (Δother-def) background and challenged the resulting mutant strains with phages X29 and ICP3^1992^ on lawns grown for 0 or 2 hours (Fig. 3b–e). After 2 hours of growth, the Δ*hapR* mutant showed increased susceptibility to both X29 and ICP3^1992^ compared with wild type. The Δ*aphA* mutant conferred strong defense against phage X29 even at the 0 hour time point, suggesting that this mutation strongly upregulated expression of defenses that protect against phage X29, but showed only a slight increase in protection against ICP3^1992^ at 2 hours (Fig. 3 b–e). Deletion of the VqmA regulator had no impact on X29 plaquing but resulted in a slight increase in ICP3^1992^ plaquing after 2 hours (Fig. 3b–e).

**Fig. 3:**
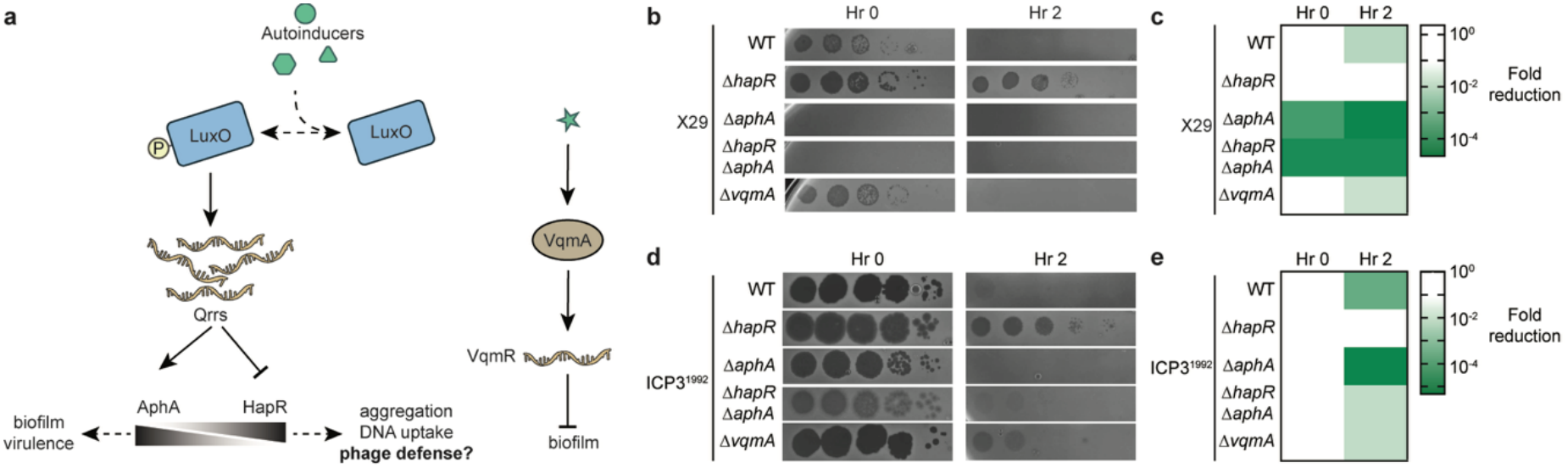
Master quorum sensing regulators control SCI-mediated density-dependent phage defense. **a**. Simplified schematic of quorum sensing in *V. cholerae*. At LCD, phosphorylated LuxO activates transcription of the Qrr regulatory RNAs, which activate AphA transcription and HapR repression. At HCD, accumulation of autoinducers leads to dephosphorylation of LuxO and upregulation of the master HCD regulator HapR^34,38^.The parallel regulator VqmA detects a distinct autoinducer to control behaviors including biofilm formation^35^. **b–e**. Spot-plating assay of phage X29 (b and c) or ICP3^1992^ (d and e) on lawns of SCI^+^ (Δother-def) strains with the indicated genotype after 0 or 2 hours of growth. Fold reduction in plaquing efficiency is compared to wild type (WT) at Hr 0. Data for (c) and (e) represent the geometric mean of *n* = 3 biological replicates.

Together, these results confirm that the major QS regulators in *V. cholerae* impact expression of SCI-encoded defenses and suggest a particularly strong role for HapR in regulation of defense systems at HCD. HapR and AphA act primarily as transcriptional repressors with varied targets that also cross-regulate each other; however, HapR can also directly activate expression of some genes^15,36,37^. These data do not distinguish whether phage defense at HCD reflects relief from direct or indirect AphA repression or HapR-dependent transcriptional activation. To determine which of these features plays a more significant role in SCI regulation, we tested a Δ*aphA* Δ*hapR* double mutant in the SCI^+^ (Δother-def) background for phage defense. This double mutant remained completely resistant to phage X29, suggesting that deleting AphA was sufficient for defense against this phage. However, the Δ*aphA* Δ*hapR* mutant was more susceptible to infection by phage ICP3^1992^ after 2 hours of growth than the Δ*aphA* mutant alone, suggesting that HapR plays some role in activating defense against ICP3^1992^, even when there is no AphA present. Taken together, these data suggest that AphA strongly represses phage defense at LCD (or in a Δ*hapR* background), and that derepression at HCD or in a Δ*aphA* strain leads to upregulation of the SCI and subsequent phage defense. However, these data also indicate that HapR activity is required to fully engage defense against some phages at HCD, suggesting additional factors may regulate expression of certain SCI-encoded defenses.

### Cappable-seq reveals pervasive internal promoters across the SCI at HCD

Although the SCI is canonically viewed as largely transcriptionally silent away from the Pc^19^, our data show that transcriptional upregulation at HCD (Fig. 1) is independent of integrase-mediated shuffling, suggesting unidentified QS-responsive internal promoters throughout the array. To map candidate promoter regions in the *V. cholerae* SCI, we performed Cappable-seq^39^ on the HCD-locked *V. cholerae* E7946 mutant, an approach that uses the vaccinia capping enzyme to enrich 5’-triphosphorylated RNA. Across the SCI, we identified 129 transcription start sites (TSSs) on both strands (98 on the positive strand and 31 on the negative strand) (Fig. 4a, Supplementary Table 2). Prior genome-wide TSS mapping efforts in *V. cholerae* also captured TSSs within the SCI in supplementary datasets^40,41^, though their functional and regulatory significance across the array has not been explored. Because SCI cassettes are flanked by repetitive *attC* sites that are recognized by the integrase to facilitate cassette shuffling^42^, we examined the spatial relationship of *attC* sites and TSSs: 18 TSSs (14%) mapped within *attC* sites, and 22 TSSs (17%) were <100 base pairs upstream of an *attC* site, raising the possibility of cross-cassette transcription occurring throughout the SCI, which could contribute to overall SCI stability.

**Fig. 4:**
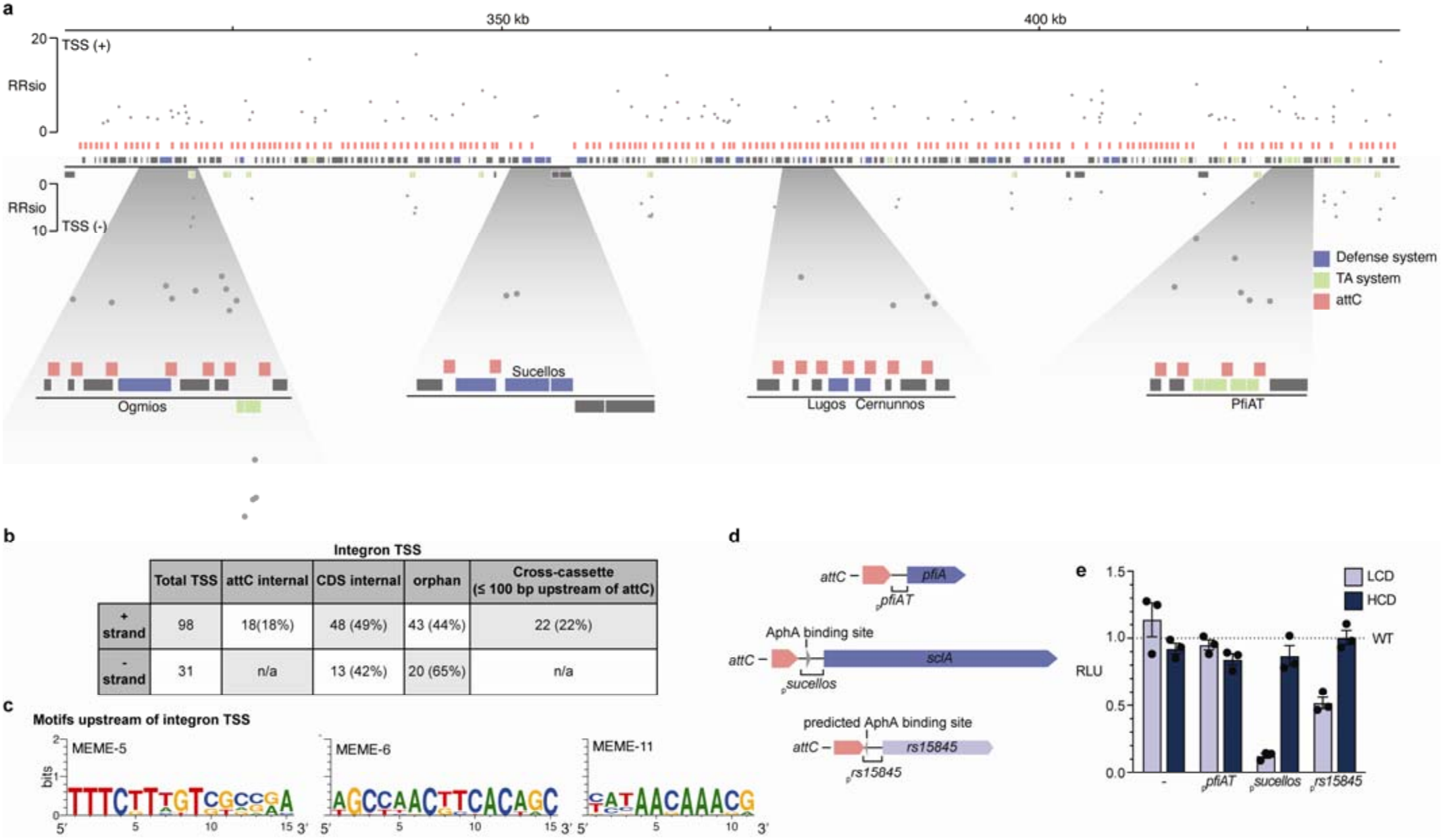
Transcription start site mapping reveals numerous internal promoters in the *V. cholerae* SCI. **a**. Transcription start sites (TSSs) identified in the *V. cholerae* SCI using Cappable-seq are represented as gray dots. TSSs in the forward (+) strand are on top, while TSSs in the reverse (-) strand are on the bottom. Expanded views of the indicated regions are below. For a complete list of TSSs identified across the HCD-locked *V. cholerae* E7946 genome, see Supplementary Table 2. **b**. Table summarizing features of the TSSs found in the SCI, including overlap with *attC* and coding sequences (CDS), as well as likely cross-cassette regulators or “orphan” TSSs, defined as being ≥ 300 base pairs upstream of the nearest CDS. **c**. Sequence logos of the most common non-*attC*-associated motifs identified using the Xstreme^44,45^ pipeline within 100 bp upstream of TSSs in the SCI. For a complete list of the motifs identified, see Supplementary Table 3. **d**. Diagram of the putative promoter regions tested in (e). The AphA binding site upstream of the Sucellos defense system was previously identified^15^. ChIP-seq data from AphA pulldowns^15^ were used as input into the MEME suite FIMO pipeline^44^ to predict AphA binding sites across the SCI, including the predicted AphA motif indicated in _p_*rs15845*. **e**. Relative luminescence (RLU) of nanoluciferase under the control of the indicated promoter in density-locked backgrounds compared to WT. Data represent the average ± s.e.m. of *n* = 3 biological replicates, shown as individual points.

Of the 17 SCI-encoded defenses, four (Sucellos, Taranis, Belenos, PfiAT) had a TSS upstream within the same cassette, whereas one (Sirona) had a TSS site located within the *attC* site immediately upstream. Six defenses (Ogmios, Divona, Damona, Lugos, Toutatis, Belisama) had their nearest TSSs located in the cassette immediately upstream. Interestingly, eight SCI defense systems appear to share TSSs (Sucellos and Divona, Lugos and Cernunnos, Toutatis and Esos, and Belenos and Belisama), while the remaining systems likely draw on TSSs further upstream or additional promoters below our detection threshold. Our pipeline did not detect the previously reported TSS corresponding to the Pc at the start of the SCI^43^, however manual inspection showed elevated reads mapped to the corresponding site in two of three biological replicates. This indicates that Pc transcription occurs at levels below our stringent thresholds for TSS detection and that our analysis likely underestimates total TSSs across the SCI.

To search for candidate promoter motifs associated with TSSs in the SCI^44,45^, we analyzed the 100 bp upstream of forward-strand SCI TSSs using the XSTREME pipeline in the MEME motif finder suite^44,45^. This analysis identified 12 enriched motif clusters (Supplementary Table 3). For five of those motifs, >50% of the instances identified upstream of TSSs overlapped with *attC* sites, suggesting that they most likely represent structural features of *attC* recombination sites rather than promoter sequences (Supplementary Table 3). The remaining motifs with more than 10 sites identified are shown in Fig. 4c and represent possible recognition sequences associated with transcriptional regulation of the SCI. Notably, motif cluster 3 (Supplementary Table 3) shares a ‘TTGC’ pattern found in AphA and LuxO binding motifs^15,36^, aligning with a previous ChIP-seq analysis that identified an AphA binding site upstream of Sucellos and pointing toward direct AphA-mediated repression at LCD^15^. However, many instances (>50%) of this motif are also found in *attC* sites, which could offer a broad mechanism to silence transcription across this large array at LCD.

To functionally test the TSSs identified by Cappable-seq, we fused three putative promoter regions to a nanoluciferase reporter: one from an HCD-upregulated defense system (_p_*sucellos*), one from a defense not upregulated at HCD (_p_*pfiAT*), and one from an uncharacterized gene in the SCI that was >15-fold upregulated at HCD (_p_*rs15845*). In density-locked *V. cholerae* E7946 strains, _p_*sucellos* and _p_*rs15845* reporters showed decreased activity in the LCD-locked background compared with the HCD-locked background, whereas the empty vector (no promoter) and the pPfiAT reporters showed no density-dependent difference. These patterns match the expected expression behavior from our RNA-seq analysis (Fig. 1) and Cappable-seq mapping (Fig. 3a), and align with AphA-mediated repression of *sucellos* at LCD. Together, these data support a revised model of SCI cassette expression in which QS-responsive internal promoters across the *V. cholerae* SCI coordinate defense expression in response to cell density.

### Density-dependent integron regulation is conserved in contemporary clinical isolates of V. cholerae

We next sought to determine whether SCI upregulation at HCD is conserved across isolates of *V. cholerae*. To that end, we selected two recent isolates of *V. cholerae* from the two major lineages currently circulating in Bangladesh^46^, each of which encode distinct defense repertoires. The BD-1 lineage strain encodes the phage satellite PLE1^47^ and the SXT integrative and conjugative element (ICE) *Vch*Ind5^48^, whereas the BD-2 lineage strain encodes PLE3 and the SXT ICE *Vch*Ind6^48^, and an additional phage defense element (PDE)^49,50^. Previous analyses of defense distribution in the SCI showed that most 7PET strains of *V. cholerae* either carry the full complement of SCI defense systems or are missing a ∼10kb segment encoding Taranis, Damona, Lugos, Cernunnos, and Brigantia systems^20^, as seen in the BD-1 and BD-2 isolates examined here.

We generated density-locked mutants of both contemporary 7PET isolates and analyzed their transcriptomes by RNA-seq. We observed widespread integron upregulation in the HCD-locked derivatives of both strains (Fig. 5a), with 62% and 54% of SCI genes upregulated in HCD-locked BD-1 and BD-2, respectively. In both strain backgrounds, 10 of 12 (83%) SCI-encoded defenses were upregulated. *Nantosuelta* also showed a >2-fold increase in expression in both strain backgrounds, though it did not meet our significance cutoff. Consistent with our initial observations in the early 7PET strain E7946 (Fig. 1), the defense system PfiAT was not upregulated in either strain (Fig. 5a). Notably, the phage satellite PLE integrates in the SCI and encodes the anti-phage defense NixI, which is not regulated by QS, suggesting that autonomous regulation of mobile elements within the SCI does not get overridden by internal QS-responsive promoters (Extended Data Fig. 3c).

**Fig. 5:**
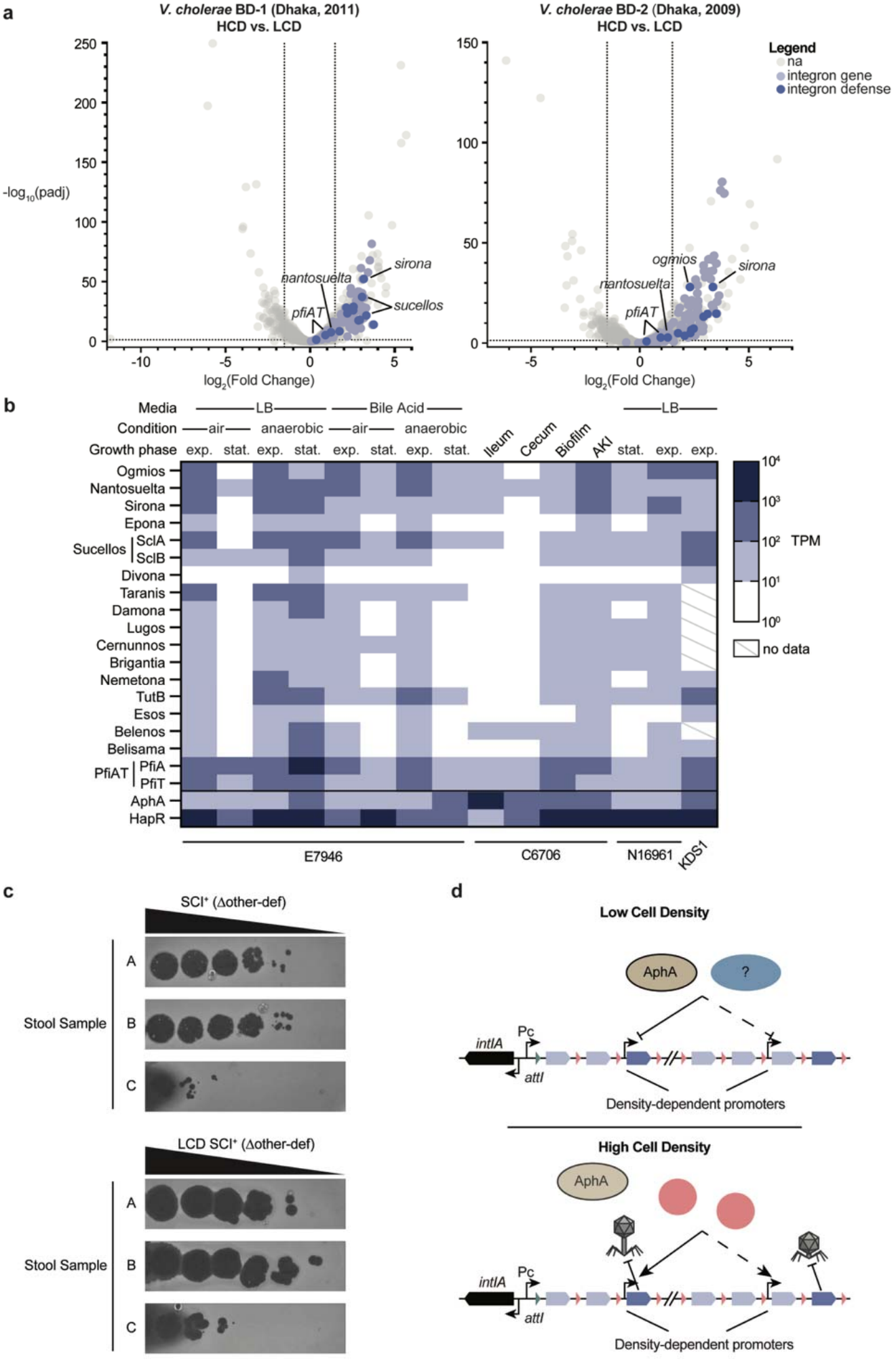
Density-dependent activation of SCI defenses is conserved across *V. cholerae* strains and limits phage detection from stool. **a** Differential expression analysis comparing SCI expression in HCD- vs. LCD-locked mutants of clinical *V. cholerae* isolates from the BD-1 and BD-2 lineages. SCI-encoded defenses detected by DefenseFinder^23–26^, including the TA system PfiAT, are in dark purple, and all other genes in the SCI are in lavender. Data represent DESeq2^27^ analysis using *n* = 3 biological replicates. **b**. SCI defense system expression, quantified as transcripts per million (TPM) from previously published transcriptomic datasets^52–56^. TPM of the indicated defense systems were averaged for each biological replicate across the indicated strains and conditions. KDS1^57^ is another BD-2 lineage strain isolated from stool in 2011 that harbors the phage satellite PLE. The conditions of each sample are indicated above. Exponential phase (exp). Stationary phase (stat). See Supplementary Table 6 for source data. **c**. Detection of phage in patient stool samples. Serial dilutions of patient stool collected in a previous study^48^ were spotted onto SCI^+^ (Δother-def) *V. cholerae* E7946 or an LCD-locked mutant of the same strain background and incubated overnight to detect plaque formation. **d**. Proposed model for QS-mediated regulation of the *V. cholerae* SCI. AphA and other factors repress transcription across the SCI at LCD, and QS at HCD leads to expression of cassettes across the SCI from QS-responsive promoters, leading to upregulation of defense systems and increased phage defense.

We also examined previously published *V. cholerae* RNA-seq datasets across additional strains and conditions and observed transcription of SCI-encoded defenses in multiple contexts (Fig. 5b). Overall, expression of SCI defenses tended to be higher in exponential phase samples than in stationary phase samples, which may suggest additional regulatory influences at late/stationary stages not captured in our density-locked assay. Expression of SCI defenses was generally low in samples from the mouse ileum or cecum, whereas transcripts were detected in biofilm samples and when *V. cholerae* was grown in virulence-gene inducing AKI media (Fig. 5b). Consistent expression of PfiAT across all analyzed datasets provides confidence in interpreting meaningful differences in expression of other defenses, although we cannot rule out the role of cassette shuffling in these studies. Together, these data suggest a layered regulatory network that tunes expression of this SCI-encoded defense reservoir across diverse environments and further challenge the view of the SCI as transcriptionally silent outside of cassette rearrangement.

### Density-locked mutants improve detection of non-ICP1 phages from patient stool samples

Finally, we tested whether LCD-locked *V. cholerae* mutants could improve phage detection in patient stool samples. Isolation and characterization of phage from cholera patient stool has been valuable for tracking *V. cholerae* evolution and surveillance^51^, even leading to the development of a phage cocktail for cholera prophylaxis^5^. Although ICP1 is the dominant phage detected in patient stool, other phages including ICP3 have also been identified, although such non-ICP1 phages are isolated much less frequently^4,33^. Given that SCI-mediated defense can restrict phage infection at HCD, we reasoned that an LCD-locked host strain could serve as a more sensitive indicator strain for detecting non-ICP1 phages, even at low titers. To test this, we selected several patient stool samples collected in Bangladesh in 2018 in which initial PCR-based screening suggested they harbored ICP3-like phages, although we had previously struggled to efficiently propagate these phages. Because ICP3^1992^ is sensitive to density-dependent defense (Fig. 2), we hypothesized that phages from these stool samples might similarly be restricted by QS-mediated upregulation. We spotted dilutions of these stool samples onto lawns of both the parent *V. cholerae* E7946 SCI^+^ (Δother-def) strain and its LCD-locked derivative. Strikingly, we found that phages in several stool samples formed larger, clearer plaques on the LCD-locked SCI^+^ (Δother-def) strain than on the otherwise isogenic non-density-locked parental strain (Fig. 5c). This strategy proved particularly helpful in detecting plaque formation in stool samples with high concentrations of antibiotics, such as stool sample C (Fig. 5c, bottom). These results indicate that density-dependent SCI-mediated phage defense can attenuate plaquing of non-ICP1 phages from cholera patient stool and that LCD-locked host strains improve phage detection.

## Discussion

Defining how bacterial defense systems are regulated *in situ* remains a pressing question for understanding their role in natural contexts. Here, we demonstrate that quorum sensing-mediated upregulation of defense systems in the *V. cholerae* SCI leads to enhanced phage defense. Using Cappable-seq, we identify dozens of transcription start sites across the SCI, challenging the canonical model in which a single cassette promoter (Pc) primarily governs cassette expression and integrase activity dictates access to downstream cassettes. Instead, we propose an updated model of SCI regulation: while the Pc may still control cassette expression at LCD, the broader SCI harbors quorum sensing-responsive promoters scattered throughout the array that drive global upregulation at HCD. Consistent with this model, analysis of diverse 7PET *V. cholerae* isolates shows widespread transcription of SCI-encoded defenses across different growth conditions. Our discovery of internal promoters that allow *V. cholerae* to express and harness these defense cassettes *in situ* within their existing array positions resolves how clinical 7PET isolates can utilize these defenses despite little evidence of SCI cassette shuffling or diversification^20,21^.

Density-dependent upregulation of the SCI has also been observed in *Vibrio parahaemolyticus*^31^, pointing to a shared regulatory logic across *Vibrio* species. Our analyses of different clinical isolates of *V. cholerae*, using both our own transcriptomic data and previously published datasets, suggest that SCI-encoded defenses are expressed in many contexts, including under anaerobic conditions and in cholera toxin-inducing AKI media (Fig. 5)^52,53^. Coupling defense expression to HCD is likely advantageous because dense bacterial populations face a heightened risk of phage predation^9^, however constitutively expressing dozens of defense cassettes at high levels could impose fitness costs from metabolic consumption and increased toxicity^2^, while intensifying selective pressure for phages to evolve counterdefenses.

Broad SCI transcription at HCD has likely been overlooked in previous transcriptomic analyses of *V. cholerae* in part because functional annotations for SCI genes remain sparse^58^. For this reason, annotation-driven analyses (such as COG enrichment) can easily overlook widespread upregulation of cassettes across the array. In addition, reliance on lab strains with impaired quorum sensing can mask or dampen density-dependent phentoypes^16,59^. Detecting phage defense phenotypes from these cassettes is also challenging because non-SCI-encoded defense systems can mask their effects and susceptibility can vary across related phage isolates. Additionally, quorum sensing can influence phage infection independently of intracellular defense systems, such as through changes in surface receptors or protease production (e.g., HapA)^60^. Here, uncovering clear density-dependent restriction required using a strain depleted of non-SCI defenses and testing multiple isolates of related phages. Nevertheless, these data suggest that quorum sensing-mediated defense expression from the SCI may protect 7PET populations from phage under diverse environmental conditions.

Cross-cassette regulation appears to be an important contributor to global upregulation of the *V. cholerae* SCI. Whereas previous work has highlighted a potential role for “gene-less” cassettes in driving expression of neighboring genes^55^, our transcription start site mapping indicates that cassettes encoding functional genes can also regulate transcription of neighboring cassettes. Because internal promoters can activate cassettes *in situ* without shuffling next to the Pc, SCI-encoded defenses can function to protect against phage from their native loci. Co-upregulation of SCI genes at HCD may also allow for synergistic interactions among defense cassettes, allowing systems with modest or undetectable activity on their own to contribute collectively to phage restriction. Together, cross-cassette regulation, potential cassette synergy, and many remaining uncharacterized cassettes could reinforce stable SCI architecture while complicating single-cassette dissection of defense phenotypes, underscoring the value of examining phage-bacterial interactions in their broader native and systems-level contexts rather than as isolated components.

These findings also have implications for better understanding the phages that co-circulate with *V. cholerae* during disease. Culture-based surveys of cholera stool have recovered few unique phage species^33,51^, even though metagenomic analyses suggest additional phages are present^4^. Further, *V. cholerae* isolates from patient stool are routinely sensitive to co-occurring phage from the same sample^48^. Such patterns may be shaped in part by transient, HCD-driven SCI defenses that restrict co-circulating phages. HCD-driven upregulation of integron-encoded defenses could protect *V. cholerae* from phage attack in later stages of infection, when bacterial loads in stool can reach 10^9^ cfu/mL^61^, potentially supporting transmission despite co-occurring lytic phages. Using LCD-locked defense-depleted “bait” strains to dampen SCI-mediated defense offers a practical tool that may enable detection of a more diverse complement of phages in patient stool or environmental samples, particularly when antibiotic treatment complicates phage detection. Understanding how specific phages engage with their bacterial host *in vivo*, and the regulatory circuits controlling bacterial immunity more broadly, will be important for interpreting the limitations of standard *in vitro* assays in assessing and predicting the potential of phage therapies.

## Methods

### Bacterial strains and growth conditions

Details on the genotypes of all strains used in this study can be found in Supplementary Table 7. Unless otherwise indicated, all strains were grown in Lysogeny Broth (LB, Miller, Fisher BioReagents) at 37°C with aeration, or on LB plates with 1.5% agar (Fisher BioReagents). When appropriate, the following antibiotics were used for culturing *V. cholerae* strains: Streptomycin (100 µg/mL), Carbenicillin (50 µg/mL), Chloramphenicol (2.5 µg/mL in solid or 1.25 µg/mL in liquid culture), Spectinomycin (100 µg/mL). When culturing *E. coli*, Carbenicillin (50 µg/mL), Chloramphenicol (25 µg/mL) or Diaminopimelic acid (300 µM) were added as appropriate.

### Phage propagation and isolation

Phages used in this study are listed in Supplementary Table 7. Phages were propagated using a double agar overlay assay as previously described^51^. Briefly, phages were mixed with the appropriate strain of *V. cholerae* to generate confluent lysis plates, then collected in STE buffer (100 mM NaCl, 10 mM Tris-Cl pH 8.0, 1 mM EDTA) and treated with chloroform. Debris was pelleted by centrifugation for 15 min at 5000 × g, and the aqueous layer was removed and stored at 4°C.

Phages ICP1^2006^, ICP1^2011^, and ICP3^2013^ were propagated on *V. cholerae* E7946^62^. Phage 145 was propagated on *V. cholerae* Vch 154 (ATCC 14100), and ICP2^2013^ was propagated on the SCI^+^ (Δother-def) strain (EK2093). All other phages used in this study were propagated on *V. cholerae* MAK757^63^ (ATCC 51352).

### *Genetic manipulation of* V. cholerae

Mutations to the *V. cholerae* genome were introduced via either allelic exchange with a sucrose counterselection vector^64^ or through natural transformation as previously described^65^.

The plasmids constructed for allelic exchange are listed in Supplementary Table 7. Briefly, deletion templates with 800 bp of homology on either side were cloned into the pCVD442 backbone^64^ using Gibson assembly^66^ and transformed into *E. coli* DH5⍰ λ-pir. Construction of the correct plasmid was validated through lacZ-based blue/white screening and Sanger sequencing (UC Berkeley DNA Sequencing Facility). Plasmids were then transformed into *E. coli* MFD λ-pir, which was used as a donor for conjugative transfer of the plasmid into the recipient strain of *V. cholerae*. Exconjugants that had successfully integrated the plasmid were selected using Carbenicillin, then plated on YT (1% w/v Tryptone, 0.5% w/v Yeast Extract) plates with 1.5% agar and 10% sucrose and allowed to grow for 2 days at 25 °C for counterselection. The resulting colonies were screened for appropriate mutations using colony PCR and verified by Sanger sequencing.

To construct Δ*aphA* and Δ*sucellos* strains, bacteria were made naturally competent as previously described^51,65^ and transformed with DNA fragments from purified PCR reactions. DNA fragments consisted of a Spectinomycin resistance cassette (*spec*^*R*^) under a constitutive promoter and flanked by frt recombinase recognition sites with 1–2 kilobases of homology to the target region. Strains were cured of *spec*^*R*^ using an inducible flippase-expressing plasmid (pFLP)^67^ and loss of *spec*^*R*^ was confirmed. Samples were sequence verified using Sanger Sequencing.

To construct the SCI^+^ (Δother-def) strain of *V. cholerae* E7946, we used successive rounds of co-transformation making kanR and specR marked deletions, followed by curing the *kan*^*R*^ and *spec*^*R*^ cassettes with pFLP. The final construct was whole genome sequenced (SeqCenter) to confirm that all deletions were intact and that there were no off-target mutations in the rest of the genome.

### Plaque assays

Phage defense was measured either via plaque or spot assay as previously described^48^. For plaque assays, bacteria were grown to an OD_600_ of 0.3, then 50 µL of culture was mixed with 10 µL of phage for 10 minutes at room temperature before adding the phage-bacteria mix to 3 mL of 0.5% LB top agar in a 6-well plate. The plates were then incubated overnight at 37°C and plaques were enumerated the following day to quantify EOP relative to replication on a wild-type background.

For spot assays, bacteria were grown to an OD_600_ of 0.3, then 150 µL of culture was mixed with 4 mL of 0.5% LB top agar and spread onto a 100 mm plate. After solidifying, 3 µL of a tenfold serial dilution of phage was either spotted immediately (Hr 0) or after two hours of static growth at 37°C. Plates were then incubated at 37°C overnight before quantifying phage replication. For spot assays, the dilution at which phage replication (defined as a zone of clearance or ≥2 plaque forming units) was observed was used to calculate fold reduction compared to replication at Hr 0.

### Whole genome sequencing

We used the DNeasy gDNA extraction kit (Qiagen) to purify genomic DNA from bacteria and phages. High titer phage samples were first treated with DNAse I to remove non-encapsidated DNA before beginning with the kit following manufacturer instructions. All samples were sent for nanopore sequencing at Seqcenter (KS712), Plasmidsaurus (KS39, ANI374), or the UC Berkeley DNA Seqencing Core (phages 4996 and 57). Genomes were assembled using the Qiagen CLC genomics workbench and annotated using RAST^68–70^. Phages 4996 and N-4 were identified as strains of ICP2 and ICP3, respectively, based on homology using nucleotide BLAST^71^.

### RNA preparation

RNA was isolated from samples as previously described^72^. Briefly, *V. cholerae* strains were grown shaking at 220 rpm in LB at 37°C to an OD_600_ of 0.3, at which point 5 mL of the sample was harvested for RNA extraction. Samples were placed on ice and all following steps were at 4°C unless otherwise noted. Samples were pelleted at 5000 × g for 5 minutes, then the supernatant was discarded. Cell pellets were resuspended in 1 mL PBS pH 7.2 (Gibco) and pelleted again at 5000 × g for 2 minutes, after which the supernatant was removed. Pellets were resuspended in 200 µL TRIzol reagent (Ambion). At this point, samples were snap frozen in liquid N2 and stored at -80°C overnight before proceeding with the RNA extraction the following day. The next day, samples were incubated at room temperature for 10 minutes, then 40 µL chloroform was added, vortexed, and incubated at room temperature for an additional 10 minutes. Samples were centrifuged for 15 minutes at 12000 × g, then the aqueous phase was transferred to tubes containing 110 µL of 2-Propanol and 11 µL of 3M sodium acetate (pH 7.4). The mixture was mixed and incubated for 10 minutes at room temperature, then centrifuged at 12000 × g for 10 minutes. The supernatant was removed, then the pellet was washed with 1 mL 75% EtOH and spun at 12000 × g for 5 minutes. The supernatant was removed and the sample was air-dried for 5-10 minutes to remove residual EtOH. The pellet was then resuspended in 20 µL of DEPC-treated water and the sample concentration and purity was read using a D30 Biophotometer (Eppendorf). Samples were then stored at -80°C. RNA sequencing was done by SeqCenter (Pittsburgh, PA) on a NovaSeq X Plus at a depth of 12 million reads. Raw reads were demultiplexed, adapter-trimmed, and quality-checked by SeqCenter.

For Cappable-seq, samples were harvested and RNA was extracted as described above. Following resuspension with DEPC-treated water, 5 µL Turbo DNAse buffer and 1 µL Turbo DNAse (Invitrogen) were added to each sample and then incubated static at 37°C for 30 minutes. After incubation, 5 µL DNAse inactivation agent was added, and samples were incubated again for 5 minutes at room temperature, and samples were centrifuged at 10000 × g for 1.5 minutes. The aqueous phase was transferred to a new tube and samples were assessed using a Bioanalyzer and Qubit (QB3 Genomics, UC Berkeley). Cappable-seq was performed by CD Genomics.

### RNA-seq analyses

Paired-end FASTQ read files were mapped to the reference sequences for the appropriate *V. cholerae* genome using Bowtie2^73^ with end-to-end and sensitive settings. To ensure quality, reads were trimmed using Trimmomatic PE^74^ with the following settings: LEADING:20 TRAILING:20 SLIDINGWINDOW:5:20 MINLEN:15. Mapped alignment files were sorted using Samtools^75^ and StringTie^76^ was used to calculate transcript abundance and generate gene count matrices for further analysis. The DESeq2^27^ function on the Galaxy webserver^77^ (default setting) was used to perform differential expression analysis comparing samples at LCD and HCD. Genes with an absolute log_2_(fold change) greater than 1.5 and an adjusted p-value (p_adj_) threshold corresponding to -log_10_(p_adj_) greater than 1.3 were considered differentially expressed. Read tracks were generated using BEDtools^78^ and visualized using the IGV web browser^79^.

For analysis of TPM in previously published RNA-seq datasets, reads were retrieved from the Sequence Read Archive and mapped as described above. TPM values for each gene were extracted using StringTie^76^. E7946 samples were mapped to the E7946 genome (GCF_002749635.1). Samples from C6706 were mapped to genome GCF_013085075.1. Samples from N16961 were mapped to genome GCF_000006745.1. To map KDS1, reads from Bioproject PRJNA1056466 were assembled using Qiagen CLC genomics workbench and annotated with Prokka^80^, then used as a reference for mapping.

### TSS identification

To identify TSSs, paired-end FASTQ read files were trimmed using TrimGalore^81^ and mapped to the *V. cholerae* E7946 genome (accession NZ_CP024162 and NZ_CP024163 for chromosome 1 and 2, respectively) using Bowtie2 with local mapping^73^. Mapped alignment files were sorted using Samtools^75^ and the resulting bam files were used as input for the bam2firstbasegtf function from Ettwiller *et al*.^39^ to call the first base position in every read mapped as a TSS (cutoff 1.5). To reduce noise in the samples, TSS for each biological replicate were clustered using cluster_TSS with a 5-bp cutoff. Finally, the resulting TSSs were filtered to retain TSSs detected across all three biological replicates within ± 5 bp. “Orphan” TSSs were identified as TSSs >300 bp upstream of the closest coding sequence^40^.

### Motif identification

Defense systems were identified using DefenseFinder^23–26^ and manual curation based on sequence alignments performed using the Qiagen CLC workbench. Integron loci and *attC* sites were annotated using IntegronFinder^42^ on the Galaxy webserver^77^. BEDtools^78^ intersect was used to identify TSSs within *attC* sites and CDS regions, and BEDtools flank and getfasta functions were used to extract the sequences immediately upstream of TSS in the integron. The resulting sequences were used as input to the Xstreme motif analysis pipeline^44,45^. All output motifs are reported in Supplementary Table 3.

### Nanoluciferase assays

Luminescent reporter plasmids were used to measure transcription as previously described^82^. Briefly, *V. cholerae* strains expressing the indicated plasmid were grown in liquid culture to an OD_600_ of ∼0.3 and 100 µL of culture was harvested and immediately mixed with an equal volume of ice-cold methanol. Luminescence from the nanoluciferase was measured following the manufacturer protocol for the Nano-Glo Luciferase Assay System (Promega). Briefly, samples were diluted 1:4 in cold water and mixed with an equal volume of luciferase assay reagent in a black half-area 96-well plate (Corning). Luminescence was read every minute for 6 minutes after substrate addition on a SpectraMax i3x microplate reader (Molecular Devices) or an Infinite Lumi plate reader (Tecan). At least 2 technical replicates were averaged to calculate the values for each biological replicate. Luminescence values were normalized to the OD_600_ of each sample at the time of harvest, then normalized to luminescence from the corresponding WT strain expressing the same reporter plasmid.

### Analyzing phage from stool samples

Stool samples were collected as part of a previous study, and phage spotting from stool samples was performed as previously described^48^. Briefly, a small amount of frozen stool sample was collected and mixed with 10 µL Alkaline Peptone Water (1% w/v peptone, 1% w/v NaCl, pH 9), then diluted and spotted onto the indicated *V. cholerae* host strain as described above in phage spotting assays.

### Data analysis and presentation

All experiments were performed in biological triplicate. RNA-seq mapping and TSS sites displayed in Fig. 1e and 4a, respectively, were created using IGV webserver^79^. All other plots were created using GraphPad Prism v11.1.0. Figures were assembled using Adobe Illustrator v31.0, and images from NIH BioArt were used to depict protein and RNA molecules.

## Supplementary Tables

Supplementary Table 1: DESeq2 results comparing HCD-locked *V. cholerae* E7946 to LCD-locked *V. cholerae* E7946

Supplementary Table 2: All TSSs identified in HCD-locked *V. cholerae* E7946

Supplementary Table 3: All motifs identified by the XSTREME pipeline upstream of TSSs in the integron

Supplementary Table 4: DESeq2 results comparing HCD-locked and LCD-locked mutants of *V. cholerae* BD-1 lineage isolate (Dhaka, 2011)

Supplementary Table 5: DESeq2 results comparing HCD-locked and LCD-locked mutants of *V. cholerae* BD-2 lineage isolate (Dhaka, 2009)

Supplementary Table 6: Raw data used to generate the heat map in Fig. 5

Supplementary Table 7: Strains, phages, and plasmids used in this study

## Data availability

All sequencing data collected for this manuscript will be deposited at the SRA and made accessible upon publication. Strains and plasmids used in this study are available upon request.

## Author contributions

Conceptualization, writing, and visualization: E.M.K and K.D.S. Methodology, software, and investigation: E.M.K. Supervision and funding acquisition: K.D.S.

## Acknowledgements

We thank Seed lab members past and present for helpful discussion and feedback on this project, with special thanks to Kishen Patel and Ani Chouldjian for help constructing the SCI^+^ (Δother-def) strain. We thank the Camilli (Tufts) and Taga (UC Berkeley) Labs for generously sharing strains, and the Krasileva Lab (UC Berkeley) for sharing access to their plate reader. We acknowledge the Félix d’Hérelle Reference Center for Bacterial Viruses from Université Laval (Québec, Canada) and the American Type Culture Collection (ATCC) for sharing *V. cholerae* phages. This project was supported in part by Grant number R01AI127652 to K.D.S from the National Institute of Allergy and Infectious Diseases of the National Institutes of Health. Its contents are solely the responsibility of the authors and does not necessarily represent the official views of the National Institutes of Health. This work was supported in part by funding to K.D.S. as a Biohub, San Francisco, Investigator and by the Miller Institute for Basic Research in Science, University of California Berkeley. E.M.K is supported by the Helen Hay Whitney and Robertson Foundations.

