## Extended data figures 1-3 for "Density-dependent activation of the sedentary chromosomal integron drives phage defense in *Vibrio cholerae*"

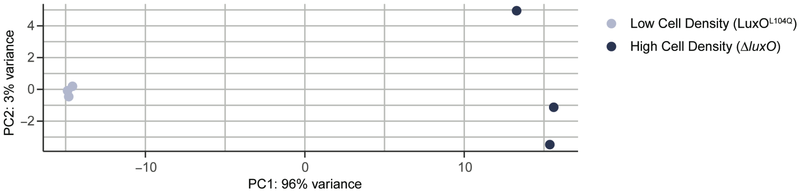


**Extended Data Fig. 1.**
Principal component analysis on the individual biological replicates used for the differential expression analyses shown in Fig. 1c and d.

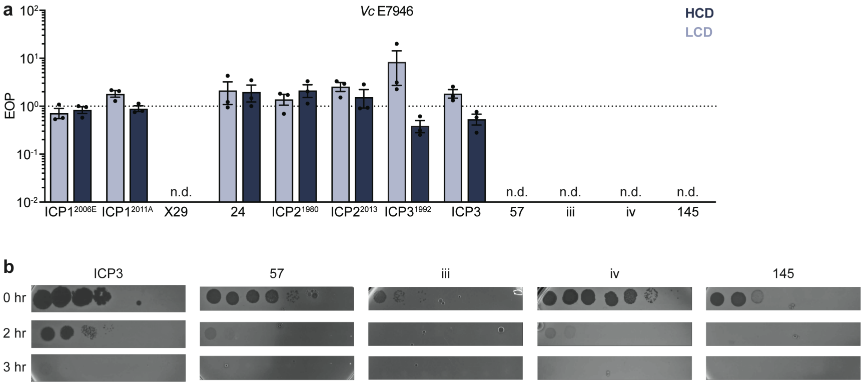


**Extended Data Fig. 2.**
**a.** Efficiency of plaquing (EOP) of a panel of phages vs. density-locked mutants of *V. cholerae* E7946. Data represent the mean ± s.e.m. of $n = 3$ biological replicates, shown as individual points. No data (n.d.) indicates phages that were unable to replicate on *V. cholerae* E7946.
**b.** Spot-plating assay measuring phage replication on $SCI^{+}$ (Δother-def) bacterial lawns grown for 0, 2, or 3 hours. Images are representative of the data quantified in 2b.

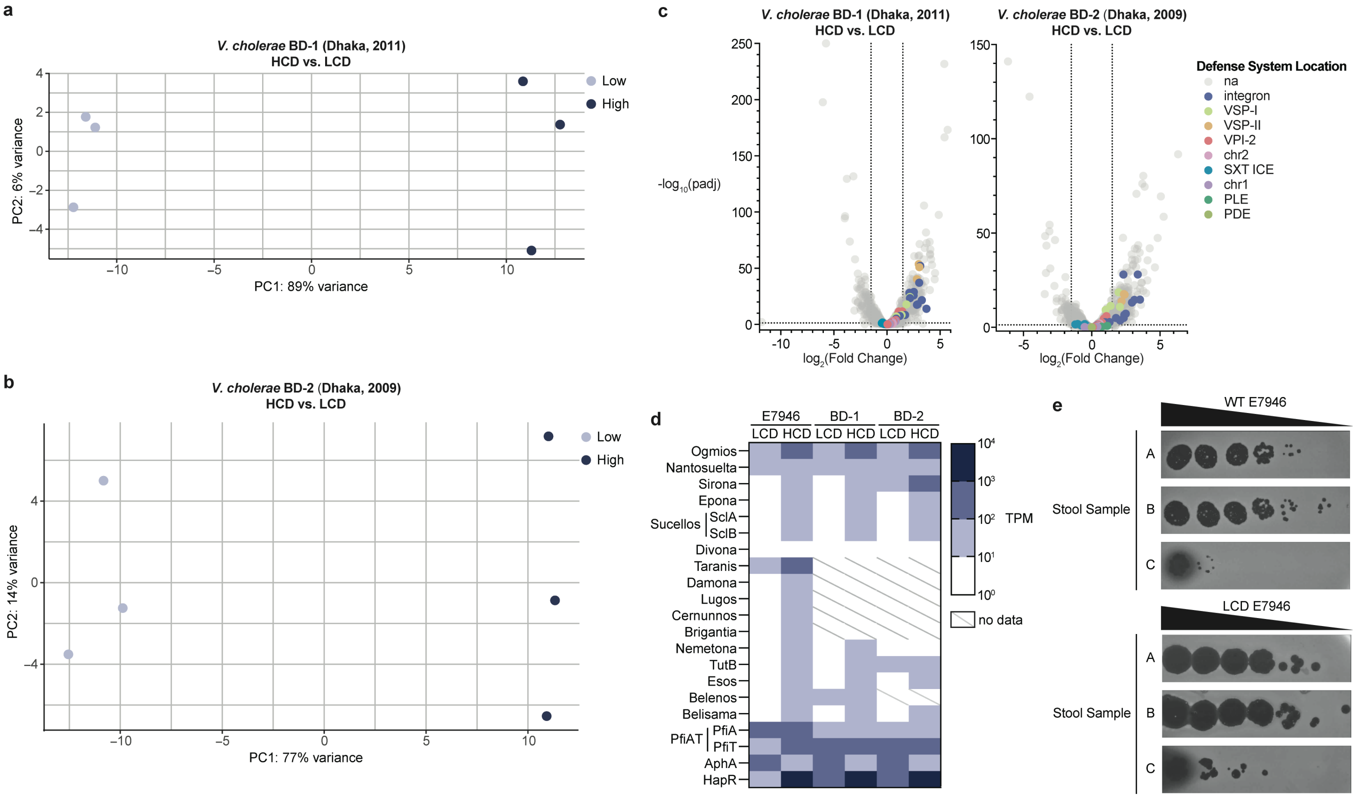


**Extended Data Fig. 3.**

**a–b.** Principal component analysis comparing the results of transcriptomic analyses for individual biological replicates for the data shown in Fig. 5a and Extended Data Fig. 3c.

**c.** Differential expression analysis comparing density-locked mutants of clinical *V. cholerae* isolates representing the BD-1 and BD-2 lineages. Defense systems are color-coded by their location on the genome. In addition to the genetic islands described for E7946 in Fig. 1a, the BD-1 and BD-2 isolates harbor additional islands: SXT ICEs, PLE phage satellites, and a PDE (BD-2 only)[48–50].

**d.** SCI defense system expression, quantified as transcripts per million (TPM) from RNA sequencing datasets collected for this study. TPM of the indicated defense system were averaged for each biological replicate across the indicated strains. Low cell density-locked (LCD). High cell density-locked (HCD). The Taranis, Damona, Lugos, Cernunnos, and Brigantia systems are missing from the BD-1 and BD-2 samples investigated here, as previously noted in other 7PET strains[20].

**e.** Detection of phage in patient stool samples. Serial dilutions of patient stool were spotted onto wild type (WT) *V. cholerae* E7946 or an otherwise isogenic LCD-locked mutant and incubated overnight to detect phage replication.
